# Long-chain fatty acid-hybrid lipids in Archaea

**DOI:** 10.64898/2026.12.08.772429

**Authors:** Su Ding, Joshua N. Hamm, Nicole J. Bale, Jianzhi Zhang, Zhilai Hong, Tong Si, Dimitry Y. Sorokin, Anja Spang, Jaap S. Sinninghe Damsté

**Affiliations:** State Key Laboratory of Geomicrobiology and Environmental Changes, China University of Geosciences, Wuhan, China; NIOZ Royal Netherlands Institute for Sea Research, Department of Marine Microbiology and Biogeochemistry, Texel, The Netherlands; Department of Freshwater and Marine Ecology, Institute for Biodiversity and Ecosystem Dynamics (IBED), University of Amsterdam, Amsterdam, The Netherlands; State Key Laboratory of Quantitative Synthetic Biology, Shenzhen Institute of Synthetic Biology, Shenzhen Institutes of Advanced Technology, Chinese Academy of Sciences, Shenzhen, China; Winogradsky Institute of Microbiology, Federal Research Centre of Biotechnology, Russian Academy of Sciences, Moscow, Russia; Department of Evolutionary & Population Biology, Institute for Biodiversity and Ecosystem Dynamics (IBED), University of Amsterdam, Amsterdam, The Netherlands; Department of Earth Sciences, Faculty of Geosciences, Utrecht University, Utrecht, The Netherlands

**Keywords:** Archaea, lipid divide, hybrid lipids, lipidomics, molecular network

## Abstract

Archaea and bacteria construct their membranes from lipids with alternative chemistries, a core physiological difference between the two primary Prokaryote Domains that has been described as the lipid divide. In recent years exceptions to the lipid divide have been reported that challenge this rigid dichotomy. For example, several bacterial clades have been found to encode archaeal membrane lipid genes and archaea have recently been proposed to encode long-chain fatty acid biosynthesis pathways. However, the extent to which native archaeal lipids combine archaeal-type ether-linked isoprenoids with bacterial-type ester-linked fatty acyl groups within individual molecules remains poorly understood. Here we report the discovery of a family of naturally occurring fatty-acyl archaeol lipids in *Halorubrum lacusprofundi* (phylum *Halobacteriota*) that combine two ether-linked isoprenoid chains with an ester-linked fatty acyl group (C_10_–C_18_) on the same glycerol backbone. Lipidomic profiling, high-resolution mass spectrometry and comparisons with related compounds support their proposed structures. In cultures supplied with pyruvate as the sole carbon source, ¹³C labelling demonstrates endogenous synthesis of acetylated archaeol, while detection of candidate long-chain fatty-acyl archaeols supports their endogenous formation. These findings suggest that the lipid divide can be crossed at the molecular level in a naturally occurring archaeon, supporting the emerging view that the lipid divide between primary domains is not as rigid as originally thought.

## Introduction

The three domains of cellular life, Bacteria, Archaea, and Eukarya, share fundamental genetic and biochemical similarities but also differ in several key features^1–8^. One of the most striking differences relates to their distinct membrane lipid composition which has led to the concept of the so-called ‘lipid divide’^4,6,9,10^. While archaeal membranes are composed of isoprenoid chains ether-linked to *sn*-glycerol-1-phosphate (G1P), bacterial and eukaryotic membranes use fatty acid chains ester-linked to *sn*-glycerol-3-phosphate (G3P)^9,10^. However, this strict ‘lipid divide’^9,11–13^, long considered a hallmark of the deep evolutionary divisions between the domains, has been challenged by some recent discoveries^5,10,14–18^.

For instance, mixed ether–ester glycerolipids containing non-isoprenoid chains have been identified across diverse bacterial lineages, including *Rubrobacter* species^19^, subdivision 4 Acidobacteria^20^, and the sulfate-reducing bacterium *Desulfatibacillum alkenivorans*^21,22^. Membrane-spanning lipids based on diabolic or iso-diabolic acid, including tetraesters and mixed ether–ester derivatives, have also been identified in bacterial cultures^23–25^. Beyond these variations in lipid linkage chemistry, heterologous expression of lipid biosynthetic genes from members of the Fibrobacteres–Chlorobi– Bacteroidetes (FCB) superphylum in *Escherichia coli* resulted in the synthesis of ether-linked isoprenoid lipids^26^.

Eukaryotes, which are hypothesized to have originated from the merging^27^ of at least one Asgard archaeal partner^28–32^ and an alphaproteobacterial symbiont^33–35^, have membrane lipids that differ in composition across different compartments^36,37^. While they are predominantly comprised of glycerophospholipids, glycerolipids, sphingolipids, and sterol lipids they also include less abundant lipid moieties including prenol lipids, saccharolipids and polyketides^36,37^. Most eukaryotic fatty acid chains appear to be bound to their glycerol backbone via ester-bonds as in bacteria, however some eukaryotes also contain plasmalogens, which are glycerophospholipids with a vinyl ether linkage at the sn-1 position^38–40^. Thus far, the origin of eukaryotic lipids is not fully resolved^41^: even though eukaryotic lipid membranes resemble those of bacteria, eukaryotic lipid biosynthesis pathways do not uniformly trace back to Alphaproteobacteria^42–44^.

Alongside this, multiple archaeal lineages have been found to either contain fatty acids or encode the enzymatic machinery required to synthesize G3P-based chimeric lipids^10,45–47^ but the incorporation of such lipids into archaeal membranes has not been confirmed. Recent isotope-labelling experiments demonstrated de novo fatty acid synthesis in *Sulfolobus acidocaldarius* and *Haloferax volcanii*^48^. Biochemical characterization and in vitro pathway reconstitution with enzymes from *S. acidocaldarius* identified a non-canonical fatty acid synthase complex. These findings not only substantiate the intrinsic biosynthetic potential of archaea but also raise pivotal questions about the functional integration of fatty acids within archaeal cell biology.

Meanwhile, although liposomes formed from mixed archaeal and bacterial phospholipids can form stable liposomes under laboratory conditions^14^, the limited evidence of naturally occurring mixed lipid assemblages in Archaea and Bacteria raises questions about the viability of such membrane compositions in living organisms^15,41,49^.

Recent advances in lipidomics, particularly through the application of untargeted analytical approaches integrated with molecular networking, have enabled comprehensive profiling of microbial lipidomes and facilitated the discovery of previously uncharacterized lipid species^50^. In this study, we employed an untargeted lipidomic approach to study the lipidome composition of the haloarchaeon *Halorubrum lacusprofundi* and identify a previously uncharacterized class of hybrid archaeal-bacterial lipids. These molecules feature long-chain fatty acids linked via a glycerol backbone to archaeol, the principal membrane lipid of this archaeon. To determine the origin of the fatty acid moieties incorporated into these hybrid lipids, whether synthesized endogenously or derived from exogenous carbon sources, we cultured *Hrr. lacusprofundi* using defined substrates including pyruvate, acetate, and supplemented palmitic acid. Additionally, we investigated the functional role of these lipids through growth-phase-dependent assays under yeast medium conditions. We identified homologs of the putative archaeal fatty acid biosynthesis pathway within the *Hrr. lacusprofundi* genome alongside six candidate genes that may be responsible for hybrid lipid biosynthesis. Genomic analyses of the archaeal domain indicate that respective genes are conserved across diverse archaeal taxa, suggesting that the capacity to synthesize fatty acid–archaeol hybrid lipids may be more widespread across the archaeal domain but further experimental work is needed to confirm this.

## Results

### Untargeted lipidomics reveals a family of hybrid lipids

To investigate archaeal lipid diversity beyond the major membrane-lipid classes, we re-examined the lipidome of *Hrr. lacusprofundi* cultivated in DBCM2 medium and harvested at mid-exponential phase (12 hours)^50^. The dataset reported in our recent study^25^ comprised 246 lipid species, represented in a molecular network in which species were clustered by mass spectral similarity and node size indicated relative abundance (Fig. 1). These included core archaeol (AR) and AR-based phospholipids, such as phosphoglycerosulfates (PGS), phosphoglycerols (PG), phosphate (PA), phosphoglycerophosphate methyl ester (PGP-Me), biphosphoglycerols (PGPG), and cardiolipins (CL). Other species included monoglycosyl (1G) and diglycosyl (2G) AR derivatives, sulfur-containing lipids distinct from PGS, such as sulfated diglycosyl lipids, and other neutral isoprenoid lipids, including menaquinones (MK), squalene, and bacterioruberins.

**Fig. 1.**
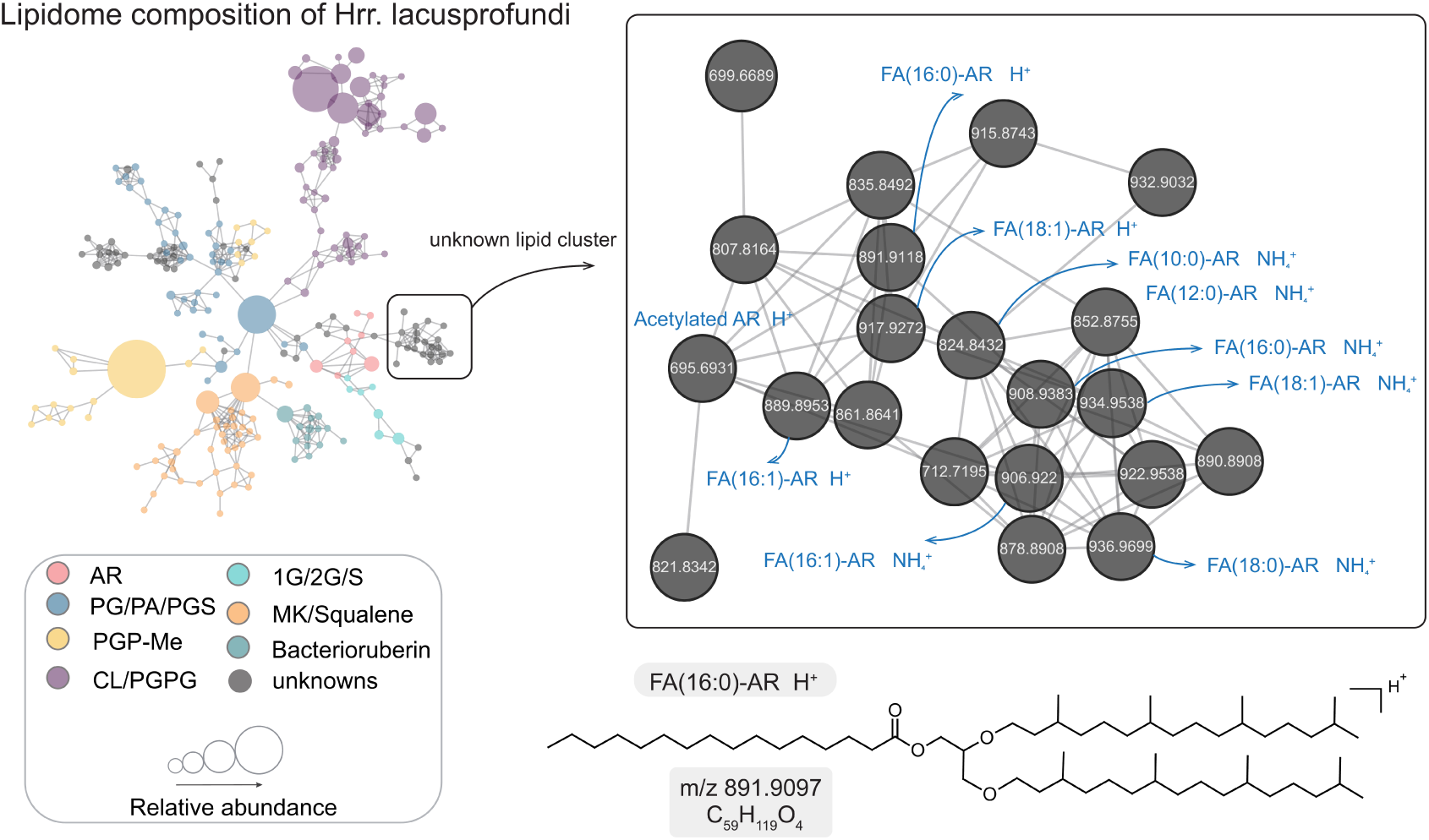
Molecular networking identifies a family of hybrid lipids in *Halorubrum lacusprofundi*. Molecular network of the lipidome of *Hrr. lacusprofundi* cultivated in DBCM2 medium and harvested at mid-exponential phase (12 h). Nodes represent lipid features, edges connect features with similar tandem mass spectra, node size indicates relative abundance and colours distinguish lipid classes. The boxed region is expanded to show a cluster of previously uncharacterised lipids, including acetylated archaeol (AR) and long-chain fatty-acyl archaeol (FA-AR) species assigned in this study. Node labels indicate precursor *m/z* values; blue annotations identify assigned hybrid lipids and their protonated or ammoniated ions. The proposed structure of FA(16:0)-AR illustrates the combination of two ether-linked isoprenoid chains and an ester-linked fatty acyl group on a glycerol backbone. PG, phosphoglycerols; PA, phosphate; PGS, phosphoglycerosulfates; PGP-Me, phosphoglycerophosphate methyl ester; CL, cardiolipin; PGPG, biphosphoglycerols; 1G and 2G, mono- and diglycosyl lipids; S, sulfur-containing lipids; MK, menaquinones.

Among the 246 lipid species, 60 remained structurally uncharacterized. Approximately one-third of these unknowns showed mass spectral similarity to known AR-containing lipids, suggesting related core structures (Fig. 1). These species gave rise to substantially lower mass spectrometric peak intensities than the major intact polar lipids PGP-Me-AR and PG-AR (Fig. 2A), and their peaks only became apparent after 100-fold signal magnification (Fig. 2B). Examination of their accurate masses and their fragmentation under MS^2^ supported their assignment to a family of fatty-acyl archaeol lipids (FA-AR), in which a fatty acyl group is ester-linked to the glycerol backbone of AR. The assigned species included acetylated AR and FA-AR species with fatty acyl chains ranging from C₁₀ to C₁₈ and varying degrees of unsaturation.

**Fig. 2.**
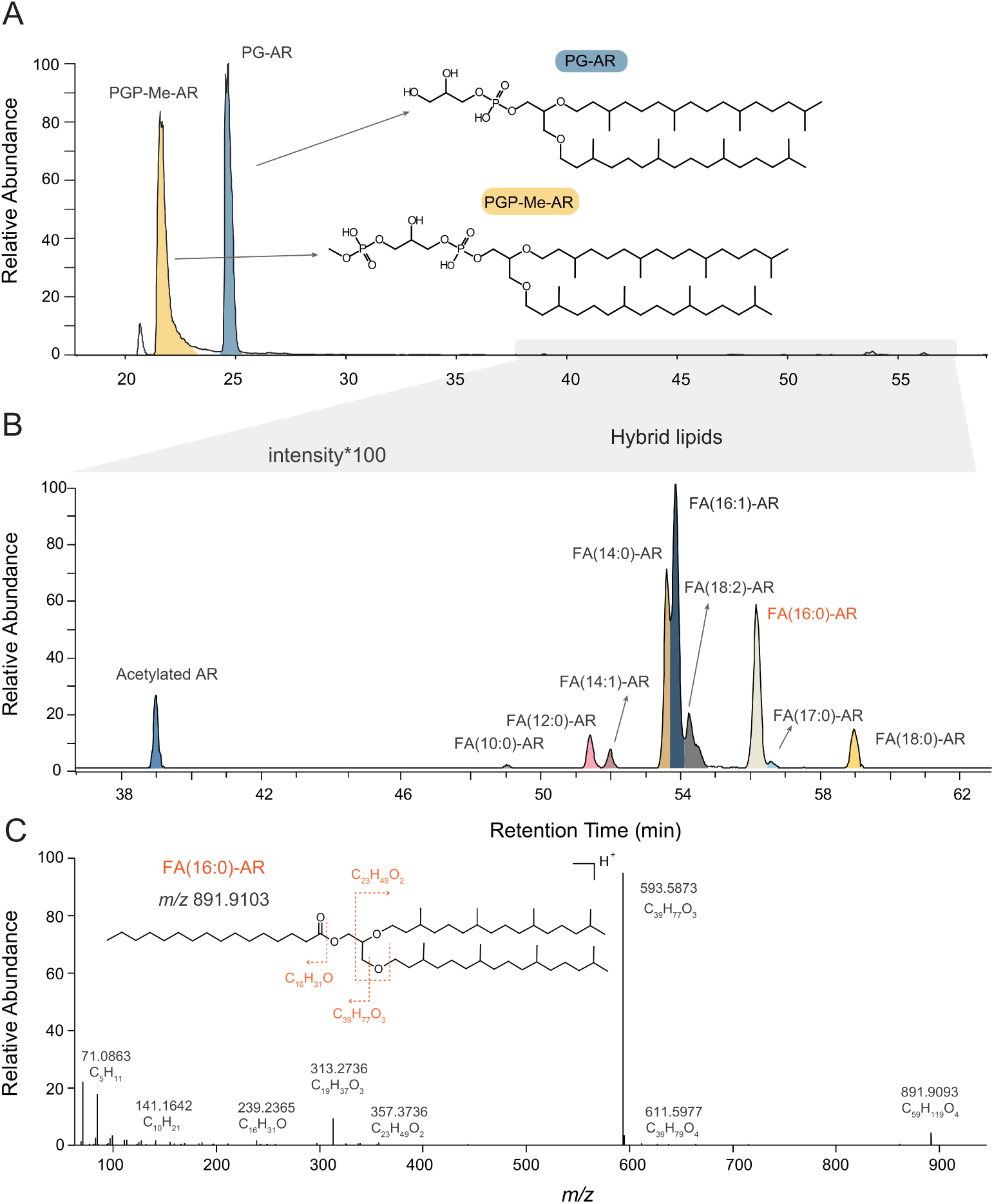
Chromatographic and tandem mass spectrometric characterisation of naturally occurring hybrid lipids. A, Lipid chromatogram of *Hrr. lacusprofundi* grown in DBCM2 medium containing yeast extract, showing the major membrane lipids phosphatidylglycerol–archaeol (PG-AR) and phosphatidylglycerophosphate methyl ester–archaeol (PGP-Me-AR), with their structures. B, Expanded late-eluting region with a 100-fold increase in signal scale, revealing acetylated archaeol and FA-AR species with C10–C18 fatty acyl groups. FA(*x*:*y*) denotes a fatty acyl group with *x* carbon atoms and *y* double bonds. C, MS/MS spectrum of the protonated FA(16:0)–AR precursor at *m/z* 891.9103. Annotated product ions include C39H77O3^+^ (*m/z* 593.5873), C23H49O2^+^ (*m/z* 357.3736), C19H37O3^+^ (*m/z* 313.2736) and C16H31O^+^ (*m/z* 239.2365), supporting the proposed structure. Dashed lines indicate cleavage sites associated with the annotated fragments. Product-ion intensities are expressed relative to the most intense peak.

A representative species assigned as FA(16:0)-AR yielded a protonated molecular ion at *m/z* 891.9103, consistent with the elemental composition C₅₉H₁₁₉O₄⁺ (Δmmu = −0.01; Fig. 2C). Its MS² spectrum contained a dominant product ion at *m/z* 593.5873, assigned as C₃₉H₇₇O₃⁺ (Δmmu = −0.58). The mass difference of 298.3230 Da was consistent with the neutral loss of C₂₀H₄₂O, supporting the presence of a C₂₀ isoprenoid ether substituent. An additional product ion at *m/z* 357.3736 was assigned as C₂₃H₄₉O₂⁺ (Δmmu = −0.89). Product ions at *m/z* 313.2736 (C₁₉H₃₇O₃⁺, Δmmu = +0.12) and *m/z* 239.2365 (C₁₆H₃₁O⁺, Δmmu = +0.44) further supported the presence of a palmitoyl group ester-linked to the AR glycerol backbone. Together, these fragmentation features strongly support the assignment of this species as FA(16:0)-AR.

### Additional structural evidence for FA–AR lipids

We could not isolate sufficient FA–AR material from *Hrr. lacusprofundi* for nuclear magnetic resonance (NMR) analysis. We therefore used FA-DGGGO reference lipids previously produced in engineered *Saccharomyces cerevisiae* and structurally characterized by NMR in our recent study^51^. These compounds are fatty acyl esters of 2,3-di-*O*-geranylgeranyl-*sn*-glycerol (DGGGOH), an archaeol analogue containing two fully unsaturated geranylgeranyl ether chains, each with four carbon–carbon double bonds. Their fatty acyl groups ranged from 8 to 18 carbon atoms and varied in degree of unsaturation (Fig. 3A,B).

**Fig. 3.**
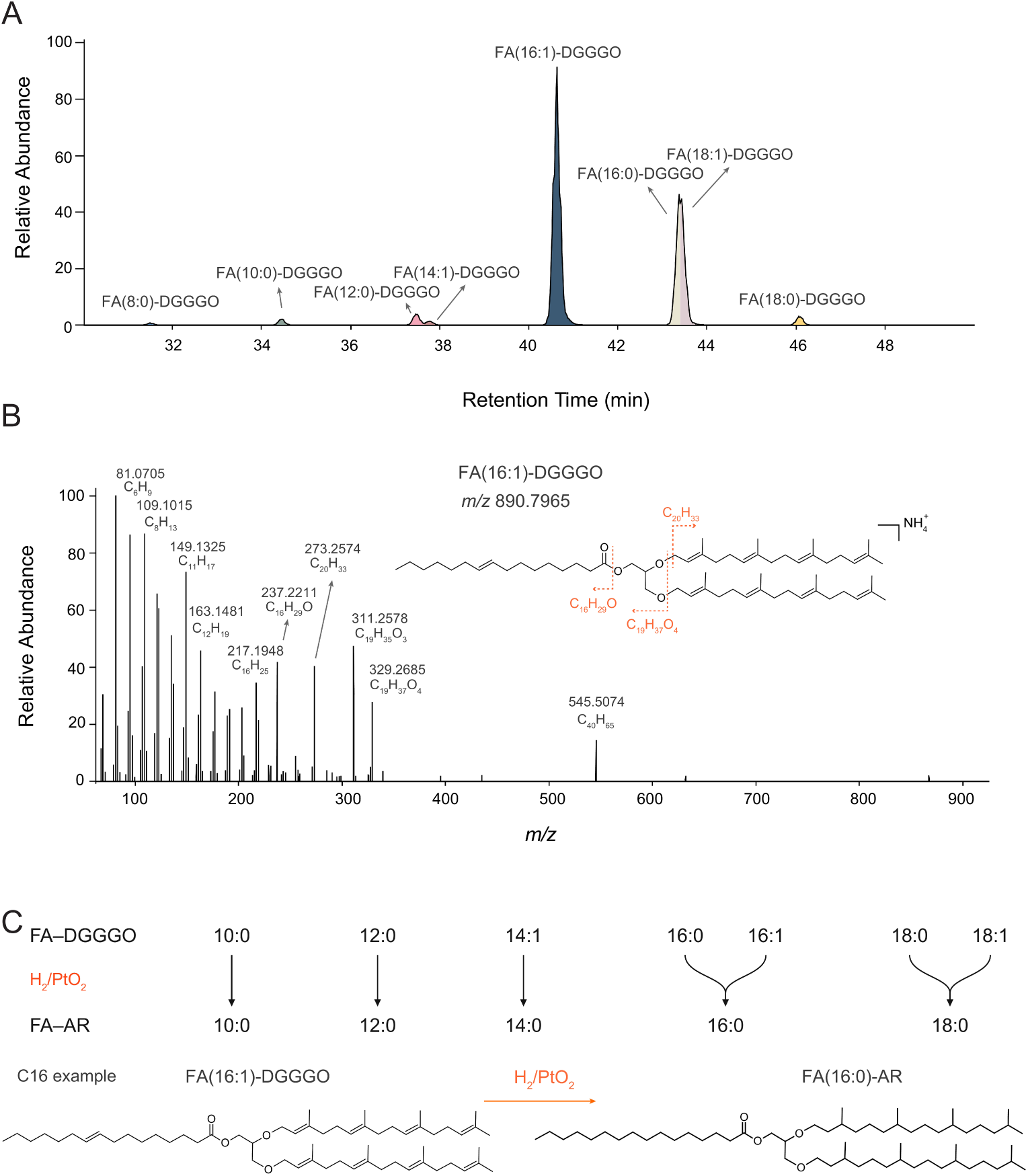
Hydrogenation of reference lipids supports the structural assignments of fatty-acyl archaeol. A, Chromatographic profile of FA-DGGGO reference lipids produced in engineered *Saccharomyces cerevisiae* and previously characterized by nuclear magnetic resonance spectroscopy. FA-DGGGO lipids are fatty acyl esters of 2,3-di-*O*-geranylgeranyl-*sn*-glycerol; each geranylgeranyl ether chain contains four carbon–carbon double bonds. The detected reference lipids carry C_8_–C_18_ fatty acyl groups with zero or one double bond. B, MS/MS spectrum of the ammoniated FA(16:1)-DGGGO precursor at *m/z* 890.7965, with annotated product ions and the corresponding cleavage sites on the structure. Intensities are expressed relative to the most intense product ion. C, Catalytic hydrogenation of FA–DGGGO reference lipids with H₂/PtO₂ saturates both geranylgeranyl ether chains and any double bonds in the fatty acyl group. The upper scheme shows the correspondence between C₁₀–C₁₈ FA–DGGGO precursors and their saturated FA–AR products. The illustrated conversion of FA(16:1)-DGGGO to FA(16:0)-AR produced a lipid matching the retention time and MS/MS spectrum of the corresponding compound in *Hrr. lacusprofundi* (Fig. 2).

We hydrogenated FA-DGGGO following the method of Schouten et al.^52^ to saturate both the geranylgeranyl chains and any unsaturated fatty acyl groups (Fig. 3C). The products were analyzed using the same UHPLC–HRMS^2^ method used for the archaeal lipidome. For example, FA(16:1)-DGGGO (Fig. 3B) was hydrogenated to yield FA(16:0)-AR, which matched the retention time and tandem mass spectrum of the corresponding lipid detected in *Hrr. lacusprofundi* (Fig. 2B, C). Together with equivalent matches for other saturated FA-AR species, this comparison provided additional support for the assigned fatty-acyl archaeol structures.

Signals consistent with long-chain FA-ARs were also detected in four additional haloarchaeal strains (Supplementary Table S1). FA(16:0)-AR was tentatively assigned in *Natronosalvus hydrolyticus*, *Natronoglomus mannanivorans* HArc-m and *Natrarchaeobius versutus* based on both retention times and accurate masses, although diagnostic MS/MS spectra were not obtained. FA(18:0)-AR was detected in *Halalkaliarchaeum* sp. These observations suggest that long-chain hybrid lipids are not restricted to *Hrr. lacusprofundi*.

### Acetylated archaeol labelling and long-chain FA–AR detection in pyruvate-grown cultures

As the FA–ARs were detected in *Hrr. lacusprofundi* grown with DBCM2 medium (yeast extract, Figs. 1–3) it is difficult to determine whether these lipids were synthesised de novo or from the fatty acids supplied with/from the medium. To address this possibility we investigated whether hybrid lipids were also present when pyruvate was the sole supplied carbon source. To this end, we used ¹³C-labelled pyruvate to trace carbon into acetylated archaeol and examined the same cultures for intact long-chain FA–ARs.

In PG–AR, a major membrane phospholipid, pyruvate-derived carbon could be traced to the polar headgroup. Labelled isotopologues ranged from M+1 to M+35 in a representative stationary-phase culture, with M+23 being the most abundant (Supplementary Fig. S1A). MS/MS of M+23 yielded the headgroup fragments ¹³C₃H₈O₅P⁺ (*m/z* 158.0216) and ¹³C₃H₁₀O₆P⁺ (*m/z* 176.0325), showing that all three carbons of the headgroup glycerol may derive from pyruvate (Supplementary Fig. S1C,D).

In acetylated archaeol, the label extended into the ester-linked acetyl group. M+22 was the most abundant labelled isotopologue in all three late-exponential-phase cultures (Supplementary Table S2), and M+22 or M+23 predominated among labelled isotopologues in stationary phase (Fig. 4A and Supplementary Table S3). The M+0 ion was present in unlabelled controls (Supplementary Table S4). In the labelled culture, fragmentation of M+0 yielded the diagnostic acetyl–glycerol ion C₅H₉O₃⁺ (*m/z* 117.0560), which contains three glycerol carbons and two acetyl carbons (Fig. 4B). The corresponding fragment from M+20 carried three labelled carbons (C₂¹³C₃H₉O₃⁺, *m/z* 120.0653), leaving their positions within the fragment undetermined (Fig. 4C). The M+24 precursor yielded the fully labelled fragment ¹³C₅H₉O₃⁺ (*m/z* 122.0719), establishing that *Hrr. lacusprofundi* synthesized acetylated archaeol with pyruvate supplying both the glycerol backbone and the ester-linked acetyl group (Fig. 4D).

**Fig. 4.**
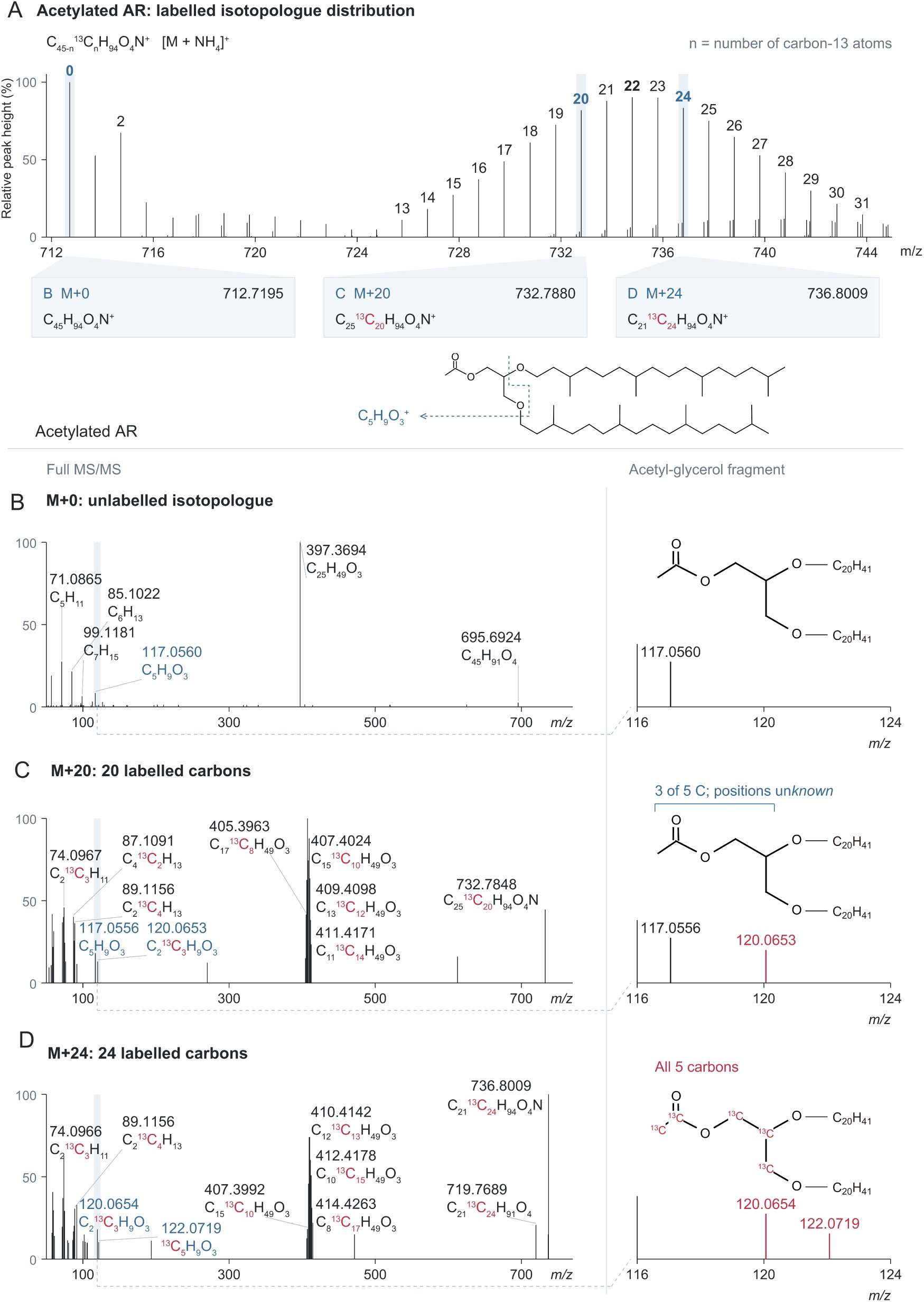
Pyruvate-derived carbon labels both the glycerol backbone and the acetyl group of acetylated archaeol. Representative stationary-phase spectra from *Hrr. lacusprofundi* grown with pyruvate as the sole supplied carbon source, provided as a 1:1 mixture of ^13^C-labelled and unlabelled pyruvate. A, MS1 isotopologue distribution of ammoniated acetylated archaeol, [M + NH4]^+^, over *m/z* 712–744. Numbers above assigned peaks indicate the number of ^13^C atoms; M+*n* denotes an isotopologue containing *n* labelled carbons. The labelled envelope peaks at M+22. Shaded windows connect M+0, M+20 and M+24 to the MS/MS spectra in B–D. The structure indicates the five-carbon acetyl–glycerol unit retained in the diagnostic fragment. B, The unlabelled isotopologue within the labelled culture yields C5H9O3^+^ at *m/z* 117.0560. C, The M+20 precursor yields C_2_^13^C_3_H_9_O_3_^+^ at *m/z* 120.0653, placing three labelled carbons within this five-carbon unit without resolving their individual positions. D, The M+24 precursor yields the three-carbon-labelled fragment at *m/z* 120.0654 and the fully labelled fragment ^13^C5H9O3^+^ at *m/z* 122.0719. The latter identifies labelling of all three glycerol carbons and both acetyl carbons. Full MS/MS spectra are shown on the left and corresponding enlarged fragment regions and structural interpretations on the right. Dashed blue lines link the diagnostic regions; red annotations indicate ^13^C labelling. Each full MS/MS spectrum is normalised independently to its most intense peak.

Because of their low signal intensities, the isotopologues of the long-chain FA–ARs did not give rise to any MS/MS spectra, so it was not possible to specifically examine ¹³C uptake into their fatty acyl chains. However, in the full MS spectra, candidate M+0 ions matched the corresponding peaks in unlabelled pyruvate-grown controls from the same growth phase. Across the detected candidates, precursor masses and retention times differed from the control medians by at most 4.1 mmu and 0.03 min, respectively (Supplementary Table S5). The FA(16:0)–AR was detected more consistently across cultures than the FA(18:0)–AR, and neither were detected in corresponding blank analyses (extraction blank, solvent blank and medium blank). Cultures had been transferred three times in pyruvate medium before the experiment, and 16S rRNA gene amplicon profiling before the experimental transfer assigned 99.65% of background-corrected reads to *Halorubrum*, with low numbers assigned to other taxa (Extended Data 1; Materials and Methods). Ultimately, the presence long-chain FA–ARs in *Hrr. lacusprofundi* grown on pyruvate suggests that these lipids were formed endogenously.

### Growth-associated decline in hybrid-lipid abundance

To explore the potential physiological role of hybrid lipids, we compared their temporal abundance patterns with those of the bulk lipidome and major membrane lipids during cultivation of *Hrr. lacusprofundi*. Cultures were grown in DBCM2 medium containing yeast extract and sampled at 0, 12, 24 and 48 h. The 16S rRNA gene copy number remained relatively stable throughout the experiment (Fig. 5A), whereas OD₆₀₀ increased from approximately 0.22 to 0.68, with most of the increase occurring during the first 12 h and cultures approaching stationary phase by 48 h (Fig. 5B). For the lipid comparisons, integrated LC–MS peak areas were normalised to the DGTS-d₉ internal-standard response and expressed as response units (RU) per gram of dry biomass. The summed response of more than 280 detected lipids fluctuated between 7.1 × 10³ and 12.8 × 10³ RU g⁻¹ dry biomass over the 48-h cultivation period (Fig. 5C). The responses of the major archaeal membrane lipids PG–AR and PGP-Me–AR both decreased initially, after which PG–AR fluctuated and PGP-Me–AR reached its highest response at 48 h (Fig. 5D). The total hybrid lipid response decreased progressively from 126 ± 77 RU g⁻¹ dry biomass at 0 h to 8.8 ± 2.8 RU g⁻¹ dry biomass at 48 h (mean ± s.d.), a reduction of approximately 93% (Fig. 5E). As cultures approached stationary phase, the hybrid lipid response declined more sharply than the summed lipid response or the responses of the two major membrane lipids.

**Fig. 5.**
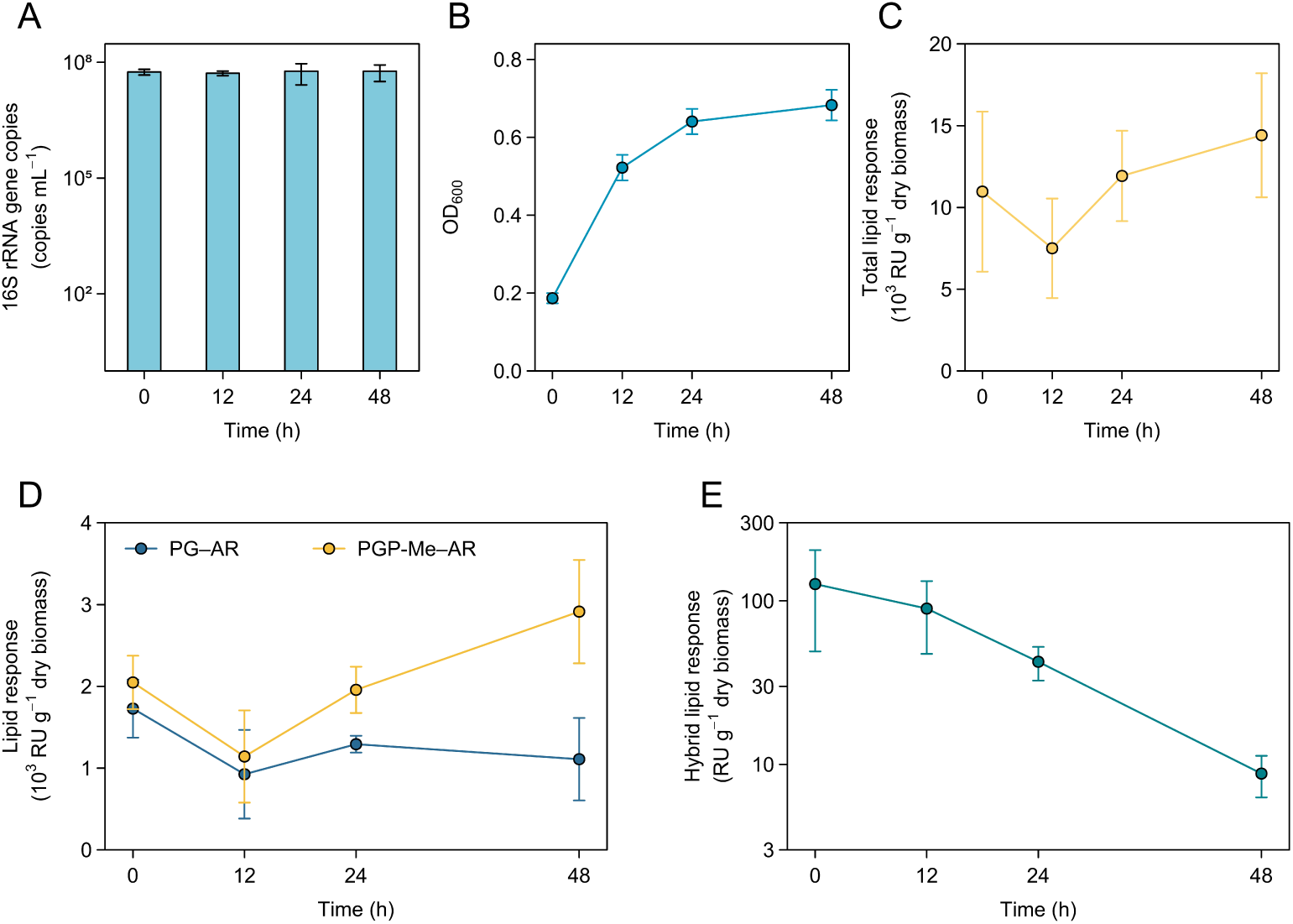
Hybrid lipid response declines during growth of *Halorubrum lacusprofundi*. Cultures grown in DBCM2 medium containing yeast extract were sampled at 0, 12, 24 and 48 h. A, 16S rRNA gene copy number per ml of culture. B, Optical density at 600 nm (OD₆₀₀). C, Summed response of all detected lipids. D, Responses of the major membrane lipids PG–AR (blue) and PGP-Me–AR (yellow). E, Summed response of acetylated archaeol and long-chain fatty-acyl archaeol (FA–AR) species. Integrated lipid peak areas were normalised to the DGTS-d9 internal-standard response and to dry biomass, accounting for the fraction of the extract injected. Responses are expressed in response units (RU) per gram of dry biomass and shown in units of 10³ RU g⁻¹ in C and D and RU g⁻¹ in E. Data are means ± s.d. from three independent cultures. The vertical axes in A and E are logarithmic. PG–AR and PGP-Me–AR denote phosphoglycerol–archaeol and phosphoglycerophosphate methyl ester–archaeol, respectively. DGTS denotes diacylglyceryl trimethylhomoserine.

Together, these results reveal a pronounced decline in biomass-normalized hybrid-lipid abundance as cultures approached stationary phase, without a comparable decrease in total lipid abundance or the major archaeal membrane lipids.

### Candidate biosynthetic genes and pathways for hybrid lipid synthesis

To identify genes involved in the production of the FA-AR we annotated the *Hrr. lacusprofundi* genome and screened it for known fatty acid and archaeol modifying enzymes. We detected putative homologs for all steps of a putative archaeal fatty acid biosynthesis pathway reported recently in several other archaea^48^ (Fig. 6A). Alongside this, we identified a homolog of YvoF gene encoding the enzyme O-acetyltransferase previously associated with synthesis of acetylated AR^53^. Through manual screening of the genome we detected genes which may encode candidate enzymes for the biosynthesis of full-length FA-AR hybrid lipid on the basis of functional domains present ( Extended Data 2 and 3). The top two candidates (NMLBEPJI_16560 and NMLBEPJI_06730) both encode genes predicted as phospholipase/carboxylesterases and NMLBEPJI_16560 was further annotated with the Enzyme Commission (EC) number corresponding to triacylglycerol synthase (EC 2.3.1.20). Two further genes (NMLBEPJI_07080 and NMLBEPJI_24580) were identified as candidate esterase/lipases that may be involved in cleaving the fatty acid from the hybrid lipid. In addition to these candidates, we identified a putative phospholipase with a cardiolipin synthase domain (NMLBEPJI_29820) that is not the main cardiolipin synthesis gene, and several genes of unknown function with acyl-binding domains (NMLBEPJI_16470, NMLBEPJI_21260, NMLBEPJI_26440, NMLBEPJI_28530). To assess the potential for diverse archaea to produce hybrid lipids we then annotated all archaeal genomes in GTDB (r202) and screened all genomes for candidate genes that may be involved in fatty acid and hybrid lipid biosynthesis (Extended Data 4. Our results indicate that the capacity to synthesise fatty acids de novo is widespread across archaea in agreement with previous analyses^48^ (Fig. 6B). Genes homologous to *Hrr. lacusprofundi* candidate FA-AR synthesizing enzymes were also identified across diverse archaeal lipids though were comparatively less widespread than FA synthesis genes as was the gene responsible for acetylated AR synthesis (Fig. 6B).

**Fig. 6.**
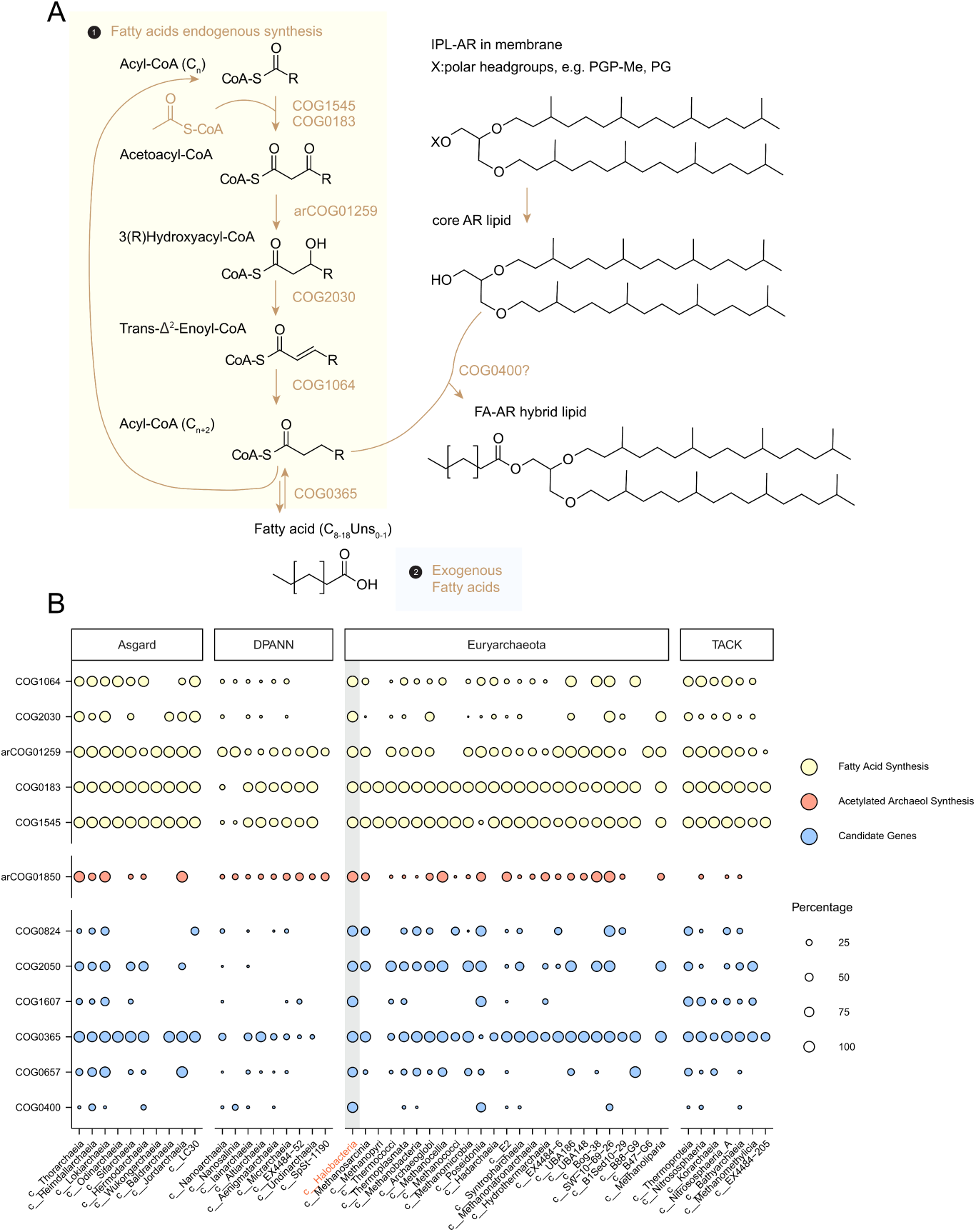
Proposed routes to hybrid lipid synthesis and the distribution of associated genes across Archaea. A, Proposed contributions of endogenous fatty acid synthesis and exogenous fatty acids to FA-AR formation in *Hrr. lacusprofundi*. The scheme connects fatty acyl-CoA elongation to the esterification of core archaeol and shows a possible route from intact polar lipids to the archaeol substrate. COG and arCOG identifiers indicate gene families identified in the genome; the question mark marks the proposed, unverified involvement of COG0400 in archaeol acylation. X denotes a polar headgroup. B, Distribution of homologues across archaeal classes in GTDB release 202, grouped as Asgard, DPANN, Euryarchaeota and TACK. Circle size represents the percentage of genomes in each class containing the indicated gene family. Yellow circles denote fatty acid synthesis genes, orange circles denote the gene family associated with acetylated archaeol synthesis and blue circles denote six candidate gene families potentially involved in hybrid lipid formation. Halobacteria, the class containing *Hrr. lacusprofundi*, is highlighted. IPL, intact polar lipid; AR, archaeol; CoA, coenzyme A; COG, cluster of orthologous groups; arCOG, archaeal COG.

## Discussion

It has long been established that some archaea have the capacity to synthesize fatty acids, though the function and biosynthetic pathway of these fatty acids was unclear. Recently, a putative fatty acid synthesis pathway was described in *Sulfolobus acidocaldarius* and *Haloferax volcanii*^48^. However, the purpose of these fatty acids within archaea has until now remained largely unknown. The recent discovery of wax ester biosynthesis in the haloarchaeon *Natronomonas pharaonis* by Grossi et al. (2025)^54^ revealed one route through which fatty-acyl groups can be channelled into neutral lipids. Our discovery of FA-AR lipids points to a distinct route in which fatty-acyl groups seem to be incorporated into an archaeol scaffold, combining ester-linked fatty acids with the characteristic ether-linked isoprenoid chains of archaeal lipids. The occurrence of C17:0-containing FA-AR species further suggests that odd-chain fatty-acyl groups can be incorporated into these lipids, potentially implicating propionyl-CoA alongside acetyl-CoA as a primer in fatty acid biosynthesis.

The formation of FA-AR lipids provides a new perspective on the biochemical compatibility of archaeal ether lipids with fatty-acyl esterification. Kropp et al. (2022)^53^ previously identified acetylated archaeol in haloarchaea and demonstrated that haloarchaeal YvoF acetylates geranylgeranylglycerol in vitro, establishing that archaeal ether-lipid scaffolds can undergo enzymatic acyl modification. Moreover, Zhang et al. (2023)^51^ demonstrated that archaeal-type ether lipids can be esterified with fatty acids in engineered *Saccharomyces cerevisiae*, producing hybrid neutral lipids through the activity of yeast and archaeal DGATs. These studies established important precedents for acyl modification and hybrid-lipid formation but did not demonstrate the natural production of longer-chain fatty-acyl archaeol lipid moieties by an archaeal organism. Our findings extend this biochemical compatibility to a native archaeal system, where FA-AR lipids retain the characteristic phytanyl ether chains of archaeol, with variable unsaturation confined to the ester-linked fatty-acyl groups, in contrast to the fully unsaturated geranylgeranyl ether chains of the FA-DGGGO lipids produced in engineered yeast. Moreover, isotope incorporation into acetylated-AR during growth on ¹³C-labelled pyruvate demonstrates that its ester-linked acetyl group can be generated from central carbon metabolism in intact cells. The continued detection of long-chain FA-AR molecules in pure *Hrr. lacusprofundi* biomass cultured with pyruvate as the sole carbon source alongside the presence of a complete set of homologs of a recently described putative archaeal fatty acid biosynthesis pathway further supports their endogenous formation by *Hrr. lacusprofundi*.

Our comparative genomics analyses further revealed the fatty acid synthesis pathway to be widespread across the archaeal domain. Alongside this, homologues of six candidate genes for FA–AR biosynthesis were also widespread among archaea, suggesting that other archaeal lineages may produce these lipids. In agreement with this, we were able to identify FA-AR lipids in the lipidomes of four additional *Halobacteriales* species representing a total of five genera (neutraphilic *Halorubrum,* and alkaliphilic *Natronosalvus, Natronoglobus, Natrarchaeobius,* and *Halalkiarchaeum*) represented by two families (*Haloferacaceae* and *Natrialbaceae*). Whether these hybrid lipids are also found in species outside the *Halobacteriales* will require further experimental work.

While the function of FA-AR lipids in the lipidome of *Hrr. lacusprofundi* is unclear, we consider two possibilities. First, an additional hydrophobic fatty acid chain may influence membrane packing and lipid organization in archaea and may therefore be utilised as a means to modulate membrane dynamics. Secondly, the FA-AR molecules may function as storage compounds, functionally equivalent to triacylglycerols found in Bacteria and Eukarya. Under the latter scenario it may be expected that *Hrr. lacusprofundi* cells consume the fatty acid chains as a source of carbon during the transition from exponential to stationary phase. The decreased abundance of FA-AR lipids during the transition from exponential phase to stationary phase in our initial experiment would be consistent with this and the structural similarity of FA-AR lipids to triacylglycerols further suggests that they may function in a similar way. Though archaea have been reported to synthesise other storage lipids such as wax esters, this is the first reported lipid structurally resembling triacylglycerols to be identified within the domain. However, the low abundance of the FA-AR lipid species within the *Hrr. lacusprofundi* lipidome contrasts that of triacylglycerol in other species and it is unclear how effective these lipids are as carbon storage at such small quantities. As a result, further experimental work will be necessary to resolve the function of these hybrid lipids within archaeal lipidomes.

## Summary

Our findings demonstrate that several haloarchaeal species naturally produce hybrid FA-AR lipids, combining ether-linked isoprenoid chains and ester-linked fatty acids within a single molecule. These results speak to the value of molecular network analyses in analysing lipidomic datasets, without which identification of FA-AR lipids would not have been possible. The cultivation and genomic evidence further support the endogenous formation of these lipids in *Hrr. lacusprofundi*. Although their physiological functions and distribution beyond haloarchaea remain unresolved, their discovery reveals an unexpected flexibility in archaeal lipid biosynthesis and provides further evidence that the lipid divide is not as rigid as originally suggested.

## Data availability

Source data are provided with this paper. The raw data of lipidome used in this study is available in MassIVE under accession link https://massive.ucsd.edu/ProteoSAFe/dataset.jsp?accession=MSV000094377. The Halorubrum lacusprofundi R1S1B genome used in this study has been deposited at DDBJ/ENA/GenBank under the accession JAXGGM000000000, BioProject: PRJNA1046704, BioSample: SAMN38507334. The version described in this paper is version JAXGGM010000000. The source data for all the figures are provided either in the Supplementary information or in the extended dataset in our data repository on zenodo https://doi.org/10.5281/zenodo.24302214.

## Code availability

All custom scripts and workflows used to generate data in this study are available in zenodo under accession code https://doi.org/10.5281/zenodo.24302214

## Acknowledgements

We thank Anchelique Mets, Michel Koenen, Ruiqiu Lai and Sihui Shi for the lipidome extraction. We acknowledge Prof. Laura Villanueva, Prof. Stefan Schouten and Dr Ellen. C. Hopmans, who provided valuable comments on the initial experiment. We thank Dr. Ellen C. Hopmans and Denise Dorhout for their support of UHPLC-Orbitrap method optimization and measurement. S.D. was supported by the National Natural Science Foundation of China (grant no. 42672450) and the Excellent Young Scientists Fund (Overseas). T.S. was supported by Guangdong S&T Program (2024B1111140001) and Shenzhen Science and Technology Program (RCJC20221008092810021). J.Z.Z. was supported by the National Natural Science Foundation of China (grant no. 3267120654). J.S.S.D. received funding from the European Research Council (ERC) under the European Union’s Horizon 2020 research and innovation program (grant agreement no.694569—MICROLIPIDS) and from a Spinoza award from NWO. A.S. has received funding from the European Research Council (ERC) under the European Union’s Horizon 2020 research and innovation programme (grant agreement No. 947317, ASymbEL), the Moore–Simons Project on the Origin of the Eukaryotic Cell, Simons Foundation 735929LPI and the Netherlands Organisation for Scientific Research (OCENW.M.22.117 to A.S.).

## Author contributions

S.D., J.N.H., N.J.B., T.S., A.S. and J.S.S.D. conceived the study. J.N.H. performed all cultivation experiments and genome analyses. S.D. analysed the lipidomic data. S.D. and N.J.B. performed lipid identification. J.Z.Z., Z.L.H. and T.S. collected the FA-DGGGO reference lipids and confirmed their structures. D.Y.S. provided four additional haloarchaeal strains for hybrid lipid screening. S.D. and J.N.H. wrote the initial manuscript with contribution from A.S. and N.J.B.. S.D., T.S., J.Z.Z., A.S. and J.S.S.D. contributed funding. All authors reviewed and discussed the manuscript and approved the final version.

## Materials and Methods

### Cultivation Experiments

*Hrr. lacusprofundi* R1S1B was cultivated as previously described^50^. Briefly, cultures were grown in DBCM2^55^ with pyruvate as the sole carbon source containing no yeast extract or peptone shaking (120 r.p.m.) at 30 °C in volumes of 250 mL to late exponential phase. Cultures were transferred a minimum of three times prior to experiments to ensure no carryover of complex components from rich media. For 13C labelling experiments media was modified to include 1:1 ratio of 13C labelled:unlabelled pyruvate. Cultures were inoculated to an OD600 of 0.05 in 330 mL of labelled and unlabelled pyruvate sole carbon source DBCM2 in triplicate and incubated shaking (120 r.p.m.) at 30 °C. Growth was measured daily using OD600 and samples for lipidomics harvested at late exponential and stationary phase. For lipidomics samples, 150 mL of culture was pelleted at 6,000 g for 30 min then washed in 30% SW and pelleted at 6,000 g for 30 min three times to remove excess media components.

Purity of the culture was confirmed with 16S rRNA gene amplicon sequencing of the culture immediately prior to transfer for lipidomics experiments. DNA was extracted and PCR amplification of the 16S rRNA gene performed using universal primers (Forward: 515-Y-F and Reverse: 806-R) with DreamTaq DNA Polymerase. PCR was performed with an initial denaturation at 95°C for 5 min, followed by 35 cycles of denaturation at 95°C for 1 min, annealing at 50°C for 30 s, and extension at 72°C for 1 min before a final extension step at 72°C for 10 min. Amplified 16S sequences were sequenced on an Oxford Nanopore Minion following library preparation with a Ligation Sequencing Kit V14 (SQK-LSK114) to a read depth of ∼50,000. Data was then analysed with a custom workflow (zenodo: amplicon_workflow. md)^56^ and summarised (Extended Data 3).

### Lipid Extraction

Lipids were extracted from the cultured samples using a modified Bligh-Dyer protocol, with medium blanks, experimental extraction blanks as well as instrumental blanks included to monitor for contamination. Each sample underwent two rounds of ultrasonic extraction (10 minutes each) using a solvent mixture of methanol, dichloromethane, and phosphate buffer (2:1:0.8, v/v/v). The combined organic phases were adjusted to a final ratio of 1:1:0.9 (dichloromethane:methanol:buffer, v/v/v) by adding more dichloromethane and buffer. This mixture was then subjected to triple re-extraction with dichloromethane. The pooled organic phases were dried under a gentle stream of nitrogen gas. The residue was resuspended in dichloromethane:methanol (9:1, v/v) containing a deuterated internal standard, 1,2-dipalmitoyl-sn-glycero-3-O-4′-[N,N,N-trimethyl(d9)]-homoserine (DGTS-d9, Avanti Polar Lipids), and filtered through 0.45 µm regenerated cellulose syringe filters (4 mm diameter, Grace Alltech).

### Lipid Analysis

Ultra-High-Performance Liquid Chromatography coupled to High-Resolution Tandem Mass Spectrometry (UHPLC-HRMS²) was used for lipidome analysis, following a reversed-phase protocol adapted from Wörmer et al.^57^ with modifications^58^. Analyses were performed on an Agilent 1290 Infinity I UHPLC system coupled to a Q Exactive Orbitrap mass spectrometer (Thermo Fisher Scientific, Waltham, MA). Chromatographic separation was achieved on a Waters Acquity BEH C18 column (2.1

× 150 mm, 1.7 μm) maintained at 30°C. The mobile phases consisted of (A) methanol/water/formic acid/ammonium hydroxide (85:15:0.12:0.04, v/v) and (B) isopropanol/methanol/formic acid/ammonium hydroxide (50:50:0.12:0.04, v/v). The gradient initiated at 95% A for 3 minutes, transitioned to 40% A over 12 minutes, then to 0% A at 50 minutes, which was held until 80 minutes. Flow rate was maintained at 0.2 mL·min^-1^.

Mass spectra were acquired across an *m/z* range of 350–2000. Full MS scans were collected at a resolving power of 70,000 (at *m/z* 200), followed by data-dependent MS² acquisition at 17,500 resolution. The instrument was externally calibrated to a mass accuracy of 1 ppm using the Thermo Scientific Pierce LTQ Velos ESI Positive Ion Calibration Solution. Dynamic exclusion was enabled with a 6-second exclusion window to prioritize detection of less abundant ions.

### Lipid data processing and molecular networking

UHPLC-HRMS² data were processed using MZmine to extract MS¹ and MS² spectra and quantify chromatographic features^59^. The workflow included mass detection, chromatogram construction, deconvolution, isotope grouping, alignment, gap-filling, and manual validation (https://ccms-ucsd.github.io/GNPSDocumentation).

Feature-based molecular networking (FBMN) was performed on the GNPS platform to explore structural relationships among detected components^60,61^. This technique organizes MS/MS spectra into networks where nodes represent consensus MS² spectra and edges indicate spectral similarity, reflecting structural resemblance among compounds. Pairwise spectral comparisons were based on shared fragment ions (minimum of six), with both precursor *m/z* differences and fragment intensities considered. Cosine similarity was used as the scoring metric, with thresholds set at 0.6^62^. Edges were retained only when spectra were among each other’s top K matches (K ≤ 10).

Spectral networking was implemented using MATLAB scripts, and networks were visualized in Cytoscape (v3.9.1)^63^. Each node could form up to ten connections, and subnetworks were capped at 100 nodes to manage complexity. For components detected in multiple ion forms (e.g., [M+H]⁺ and [M+NH_4_]⁺), abundances were summed. Spectra were also compared to the GNPS library, allowing a precursor mass difference up to *m/z* 500.

Based on spectral patterns and annotations from previous studies^64^, the detected features predominantly consisted of lipids, and the term *lipidome* is used throughout to refer to these components. Molecules within subnetworks typically shared common headgroups or cores and differed by modifications such as alkylation, unsaturation, or glycosylation. Absolute quantification was not possible due to limited availability of authentic standards; however, data were normalized to an internal standard (DGTS-d9) for semi-quantitative comparisons across samples. Deviations between measured and calculated monoisotopic *m/z* values were expressed in millimass units (mmu; 1 mmu = 0.001 Da). For singly charged ions, Δmmu was calculated as 1000 × [(m/z)calculated − (m/z)measured].

### Genomic Analyses

All genomes were functionally annotated using our previously described annotation pipeline (Annotation_Tables/1_Input/Annotations.txt^65^). Briefly, Prokka v1.14^66^ (settings: --kingdom Archaea --addgenes --force --increment 10 --compliant --centre UU --cpus 20 --norrna –notrna) was used to predict protein coding sequence. Predicted protein sequences were then functionally annotated using several databases including COGs^67^ (downloaded October 2020), arCOGs^68^ (2014 version), KO profiles from the KEGG Automated Annotation Server^69^ (downloaded April 2021), the Pfam database^70^ (release 34.0), the TIGRFAM database^71^ (release 15.0), the Carbohydrate-Active enZymes (CAZy) database^72^ (v7, downloaded August 2020), the Transporter Classification Database^73^ (downloaded April 2021), the Hydrogenase database^74^ (HydDB, downloaded July 2020), and NCBI_nr (downloaded Aug 2021). Annotation of protein domains was also performed using InterProScan^75^ (v5.62-94.0, setting: --iprlookup --goterms). Annotations were carried out as follows: COGs, arCOGs, KOs, PFAMs, TIGRFAMs, and CAZymes were annotated using hmmsearch v3.1b2^76^ (settings: -E 1e^-5^). The Transporter Classification Database and Hydrogenase Database were queried using BLASTp v2.7.1^77^ (settings: -evalue 1e^-20^). Selection of best hits from queries were performed using highest e-value and bit-score and summarised (zenodo: Annotation_clean.txt). Multiple hits were allowed for protein domain annotations with InterProScan and a custom script used to parse output (Annotation_Tables/parse_IPRdomains_vs2_GO_2.py^65^). Best blast hit from the NCBI_nr database was identified using DIAMOND v0.9.22.123^78^ (settings: blastp --more-sensitive --evalue 1e^-5^ --no-self-hits). The genome of *Hrr. lacusprofundi* was manually screened to identify genes potentially involved in synthesis of hybrid FA-AR lipids (Extended Data 1). Genes of interest were identified across the r202 GTDB archaeal database using a custom script (zenodo: Hybrid_Lip_GTDB_Search.py)^56^ to search for specific arCOG and/or COG identifiers previously identified as involved in synthesis of FA by archaea^48^, the gene responsible for synthesis of acetylated-AR and the six candidate genes identified in the *Hrr. lacusprofundi* genome. Distribution of genes was plotted using a custom R script (zenodo: Lipid_Genes_Presence_Absence.R)^56^.

