## Supplementary for "Long-chain fatty acid-hybrid lipids in Archaea"


#### Supplementary files

Supplementary Figure S1

Supplementary Tables S1–S5

### Supplementary Figure S1. Pyruvate-derived carbon in the glycerol headgroup of phosphoglycerol–archaeol

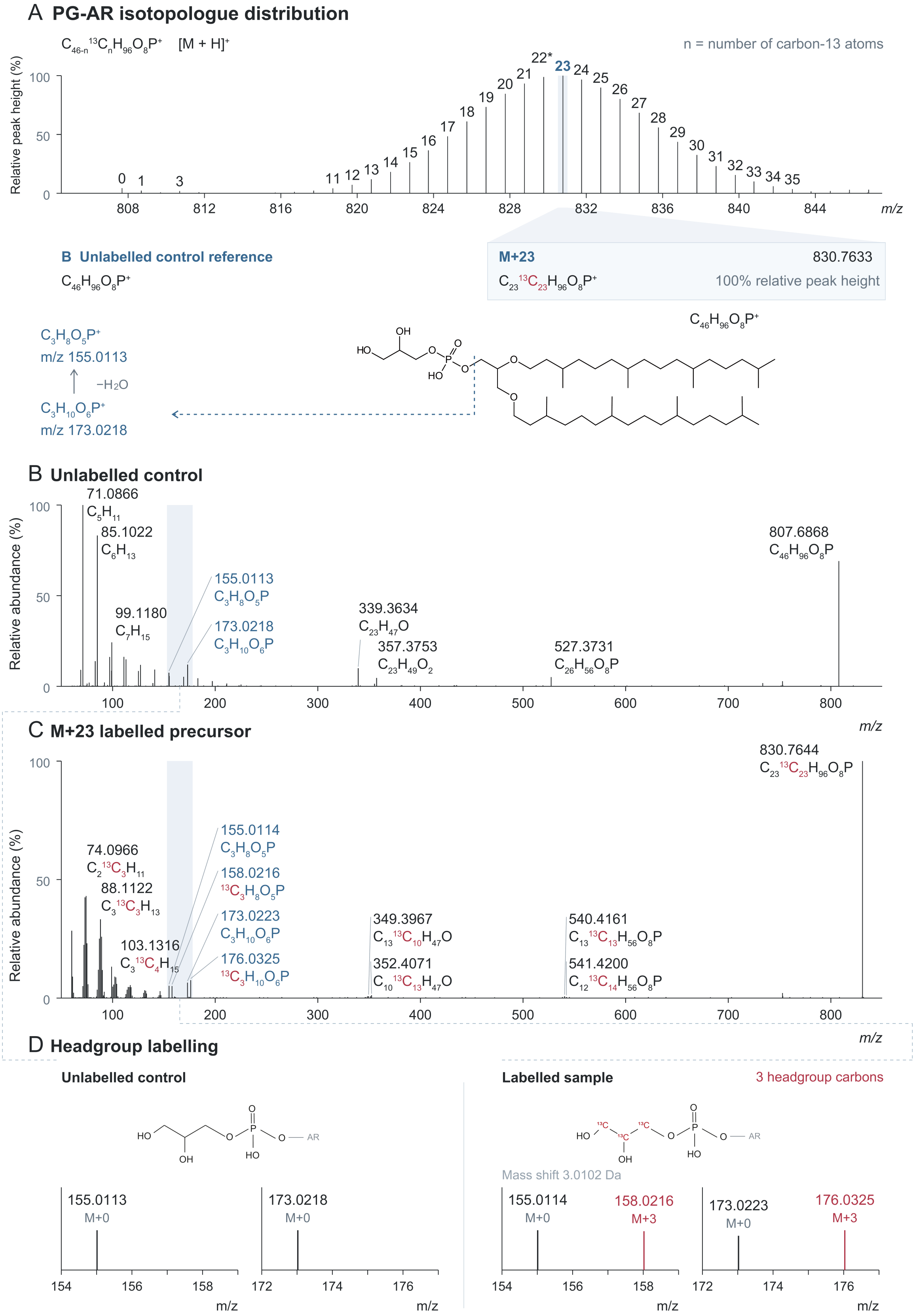


**A,** Positive-ion mass spectrum of phosphoglycerol–archaeol (PG–AR) in a representative stationary-phase culture of *Halorubrum lacusprofundi* grown with a 1:1 mixture of $^{13}C$-labelled and unlabelled pyruvate. Peak heights are relative to M+23 (100%). Numbers indicate the number of $^{13}C$ atoms. The asterisk marks the peak at nominal M+22, which was excluded from the isotopologue assignments. **B, C,** Tandem mass spectra of PG–AR from the unlabelled control (B) and of the M+23 precursor from the labelled culture (C). **D,** Expanded headgroup-fragment regions. The ions at *m/z* 158.0216 and

176.0325 show incorporation of $^{13}C$ into all three carbons of the headgroup glycerol.

#### Supplementary Table S1 | Detection of long-chain fatty-acyl archaeol (FA–AR) lipids in four additional haloarchaeal strains

| Haloarchaeal strain | FA(16:0)–AR | FA(18:0)–AR |
| --- | --- | --- |
| *Natronosalvus hydrolyticus*[1] | +[a] | – |
| *Natronoglomus mannanivorans* HArc-m[2] | +[a] | – |
| *Natrarchaeobius versutus*[3] | +[a] | – |
| *Halalkaliarchaeum sp.*[4] | – | + |

Note: +, detected; –, not detected. a FA(16:0)–AR assignments were based on MS1 precursor-ion signals and retention time; no diagnostic MS/MS spectra were obtained. MS/MS spectra were obtained for FA(18:0)–AR in *Halalkaliarchaeum sp.*

#### Supplementary Table S2 | Acetylated archaeol isotopologues in late exponential growth phase in *Hrr. Lacusprofundii* (and in followed up Tables)

| $^{13}C$ count | Candidate composition | Calculated *m/z* | L1 height (%) | L2 height (%) | L3 height (%) | Mean ± SD (%) | Reps found |
| --- | --- | --- | --- | --- | --- | --- | --- |
| 0 | $C_{45}H_{94}O_4N^+$ | 712.7177 | 39.85 | 63.94 | 58.91 | 54.23 ± 12.71 | 3/3 |
| 1 | $C_{44}{}^{13}CH_{94}O_4N^+$ | 713.7211 | 16.91 | 23.72 | 15.72 | 18.78 ± 4.32 | 3/3 |
| 2 | $C_{43}{}^{13}C_2H_{94}O_4N^+$ | 714.7244 | 22.17 | 19.86 | 21.41 | 21.15 ± 1.17 | 3/3 |
| 3 | $C_{42}{}^{13}C_3H_{94}O_4N^+$ | 715.7278 | 0.75 | 13.31 | 9.22 | 7.76 ± 6.41 | 3/3 |
| 4 | $C_{41}{}^{13}C_4H_{94}O_4N^+$ | 716.7312 | — | 0.11 | 0.50† | — | 2/3 |
| 5 | $C_{40}{}^{13}C_5H_{94}O_4N^+$ | 717.7345 | — | 0.07 | 0.27† | — | 2/3 |
| 6 | $C_{39}{}^{13}C_6H_{94}O_4N^+$ | 718.7379 | — | 2.65† | — | — | 1/3 |
| 7 | $C_{38}{}^{13}C_7H_{94}O_4N^+$ | 719.7412 | — | 3.00† | — | — | 1/3 |
| 8 | $C_{37}{}^{13}C_8H_{94}O_4N^+$ | 720.7446 | — | 0.02 | 0.03† | — | 2/3 |
| 9 | $C_{36}{}^{13}C_9H_{94}O_4N^+$ | 721.7479 | — | 2.57† | — | — | 1/3 |
| 10 | $C_{35}{}^{13}C_{10}H_{94}O_4N^+$ | 722.7513 | — | 2.21† | — | — | 1/3 |
| 11 | $C_{34}{}^{13}C_{11}H_{94}O_4N^+$ | 723.7546 | 0.12 | 2.08† | 0.11† | 0.77 ± 1.14† | 3/3 |
| 12 | $C_{33}{}^{13}C_{12}H_{94}O_4N^+$ | 724.7580 | 5.98 | 0.45 | 6.49 | 4.31 ± 3.35 | 3/3 |
| 13 | $C_{32}{}^{13}C_{13}H_{94}O_4N^+$ | 725.7613 | 11.73 | 11.91 | 11.66 | 11.77 ± 0.13 | 3/3 |
| 14 | $C_{31}{}^{13}C_{14}H_{94}O_4N^+$ | 726.7647 | 19.89 | 19.96 | 19.52 | 19.79 ± 0.24 | 3/3 |
| 15 | $C_{30}{}^{13}C_{15}H_{94}O_4N^+$ | 727.7681 | 28.88 | 30.58 | 29.09 | 29.51 ± 0.93 | 3/3 |
| 16 | $C_{29}{}^{13}C_{16}H_{94}O_4N^+$ | 728.7714 | 40.70 | 41.87 | 41.35 | 41.31 ± 0.59 | 3/3 |
| 17 | $C_{28}{}^{13}C_{17}H_{94}O_4N^+$ | 729.7748 | 52.85 | 55.57 | 54.37 | 54.26 ± 1.36 | 3/3 |
| 18 | $C_{27}{}^{13}C_{18}H_{94}O_4N^+$ | 730.7781 | 66.58 | 69.19 | 67.38 | 67.71 ± 1.34 | 3/3 |
| 19 | $C_{26}{}^{13}C_{19}H_{94}O_4N^+$ | 731.7815 | 78.64 | 81.84 | 80.48 | 80.32 ± 1.61 | 3/3 |
| 20 | $C_{25}{}^{13}C_{20}H_{94}O_4N^+$ | 732.7848 | 89.78 | 92.17 | 89.95 | 90.63 ± 1.33 | 3/3 |
| 21 | $C_{24}{}^{13}C_{21}H_{94}O_4N^+$ | 733.7882 | 95.84 | 97.68 | 96.62 | 96.72 ± 0.92 | 3/3 |
| 22 | $C_{23}{}^{13}C_{22}H_{94}O_4N^+$ | 734.7915 | 100.00 | 100.00 | 100.00 | 100.00 ± 0.00 | 3/3 |
| 23 | $C_{22}{}^{13}C_{23}H_{94}O_4N^+$ | 735.7949 | 96.36 | 99.33 | 98.62 | 98.10 ± 1.55 | 3/3 |
| 24 | $C_{21}{}^{13}C_{24}H_{94}O_4N^+$ | 736.7983 | 91.35 | 92.27 | 90.40 | 91.34 ± 0.93 | 3/3 |
| 25 | $C_{20}{}^{13}C_{25}H_{94}O_4N^+$ | 737.8016 | 81.77 | 82.18 | 80.95 | 81.63 ± 0.63 | 3/3 |
| 26 | $C_{19}{}^{13}C_{26}H_{94}O_4N^+$ | 738.8050 | 69.65 | 69.00 | 68.79 | 69.15 ± 0.45 | 3/3 |
| 27 | $C_{18}{}^{13}C_{27}H_{94}O_4N^+$ | 739.8083 | 56.78 | 56.90 | 56.84 | 56.84 ± 0.06 | 3/3 |
| 28 | $C_{17}{}^{13}C_{28}H_{94}O_4N^+$ | 740.8117 | 44.98 | 44.97 | 44.77 | 44.91 ± 0.12 | 3/3 |
| 29 | $C_{16}{}^{13}C_{29}H_{94}O_4N^+$ | 741.8150 | 33.01 | 32.50 | 32.04 | 32.52 ± 0.49 | 3/3 |

| $^{13}C$ count | Candidate composition | Calculated *m/z* | L1 height (%) | L2 height (%) | L3 height (%) | Mean ± SD (%) | Reps found |
|---|---|---|---|---|---|---|---|
| 30 | $C_{15}{}^{13}C_{30}H_{94}O_4N^+$ | 742.8184 | 23.70 | 23.07 | 22.85 | 23.21 ± 0.44 | 3/3 |
| 31 | $C_{14}{}^{13}C_{31}H_{94}O_4N^+$ | 743.8217 | 15.42 | 15.54 | 15.39 | 15.45 ± 0.08 | 3/3 |
| 32 | $C_{13}{}^{13}C_{32}H_{94}O_4N^+$ | 744.8251 | 7.08 | 8.11† | 9.05 | 8.08 ± 0.98† | 3/3 |
| 33 | $C_{12}{}^{13}C_{33}H_{94}O_4N^+$ | 745.8284 | 5.72 | 5.24 | 5.29 | 5.42 ± 0.26 | 3/3 |
| 34 | $C_{11}{}^{13}C_{34}H_{94}O_4N^+$ | 746.8318 | 2.79 | 3.07 | 3.09 | 2.98 ± 0.17 | 3/3 |
| 35 | $C_{10}{}^{13}C_{35}H_{94}O_4N^+$ | 747.8352 | 0.23 | 1.24 | 1.34 | 0.94 ± 0.61 | 3/3 |
| 36 | $C_9{}^{13}C_{36}H_{94}O_4N^+$ | 748.8385 | 0.11 | 0.71† | 0.56† | 0.46 ± 0.31† | 3/3 |
| 37 | $C_8{}^{13}C_{37}H_{94}O_4N^+$ | 749.8419 | — | 0.18† | 0.18† | — | 2/3 |

†, 5 < |mass error| <10 mmu; unflagged matches, ≤5 mmu. A dagger on a mean denotes a flagged replicate. —, unavailable; mmu, $10^{-3}$ Da. L, labelled. Three independent cultures received $^{13}C$-pyruvate. Relative height (%) = 100 × selected intensity / maximum retained intensity per sample. Mean ± sample SD requires 3/3 matches. Screened M+0–M+45. Selection: strongest match within ≤5 mmu, otherwise minimum-error match at <10 mmu. Cell shading: relative height, 0–100% (white to grey-blue); mean ± SD cells are shaded by the mean.

#### Supplementary Table S3 | Acetylated archaeol isotopologues in stationary phase

| $^{13}C$ count | Candidate composition | Calculated *m/z* | L1 height (%) | L2 height (%) | L3 height (%) | Mean ± SD (%) | Reps found |
|---|---|---|---|---|---|---|---|
| 0 | $C_{45}H_{94}O_4N^+$ | 712.7177 | 96.01 | 79.26 | 100.00 | 91.76 ± 11.01 | 3/3 |
| 1 | $C_{44}{}^{13}CH_{94}O_4N^+$ | 713.7211 | 50.53 | 41.54 | 52.60 | 48.22 ± 5.88 | 3/3 |
| 2 | $C_{43}{}^{13}C_2H_{94}O_4N^+$ | 714.7244 | 66.04 | 28.83 | 67.40 | 54.09 ± 21.89 | 3/3 |
| 3 | $C_{42}{}^{13}C_3H_{94}O_4N^+$ | 715.7278 | 1.20 | 14.28 | 3.51 | 6.33 ± 6.98 | 3/3 |
| 4 | $C_{41}{}^{13}C_4H_{94}O_4N^+$ | 716.7312 | 0.64 | — | 0.52† | — | 2/3 |
| 5 | $C_{40}{}^{13}C_5H_{94}O_4N^+$ | 717.7345 | 58.36† | 0.06† | — | — | 2/3 |
| 6 | $C_{39}{}^{13}C_6H_{94}O_4N^+$ | 718.7379 | 58.34† | — | — | — | 1/3 |
| 7 | $C_{38}{}^{13}C_7H_{94}O_4N^+$ | 719.7412 | 56.55† | — | — | — | 1/3 |
| 8 | $C_{37}{}^{13}C_8H_{94}O_4N^+$ | 720.7446 | 52.56† | — | 0.02† | — | 2/3 |
| 9 | $C_{36}{}^{13}C_9H_{94}O_4N^+$ | 721.7479 | 46.13† | — | — | — | 1/3 |
| 10 | $C_{35}{}^{13}C_{10}H_{94}O_4N^+$ | 722.7513 | 38.48† | — | — | — | 1/3 |
| 11 | $C_{34}{}^{13}C_{11}H_{94}O_4N^+$ | 723.7546 | 31.23† | 0.07† | 0.10† | 10.47 ± 17.98† | 3/3 |
| 12 | $C_{33}{}^{13}C_{12}H_{94}O_4N^+$ | 724.7580 | 0.15† | 2.30† | 0.05 | 0.83 ± 1.27† | 3/3 |
| 13 | $C_{32}{}^{13}C_{13}H_{94}O_4N^+$ | 725.7613 | 11.55 | 7.36 | 11.06 | 9.99 ± 2.29 | 3/3 |
| 14 | $C_{31}{}^{13}C_{14}H_{94}O_4N^+$ | 726.7647 | 18.68 | 14.43 | 18.16 | 17.09 ± 2.32 | 3/3 |
| 15 | $C_{30}{}^{13}C_{15}H_{94}O_4N^+$ | 727.7681 | 31.74 | 27.96 | 27.28 | 29.00 ± 2.40 | 3/3 |
| 16 | $C_{29}{}^{13}C_{16}H_{94}O_4N^+$ | 728.7714 | 42.46 | 36.32 | 37.29 | 38.69 ± 3.30 | 3/3 |
| 17 | $C_{28}{}^{13}C_{17}H_{94}O_4N^+$ | 729.7748 | 54.21 | 51.80 | 48.89 | 51.63 ± 2.66 | 3/3 |
| 18 | $C_{27}{}^{13}C_{18}H_{94}O_4N^+$ | 730.7781 | 68.38 | 64.72 | 61.04 | 64.71 ± 3.67 | 3/3 |
| 19 | $C_{26}{}^{13}C_{19}H_{94}O_4N^+$ | 731.7815 | 80.85 | 75.62 | 72.50 | 76.32 ± 4.22 | 3/3 |
| 20 | $C_{25}{}^{13}C_{20}H_{94}O_4N^+$ | 732.7848 | 89.96 | 89.00 | 81.91 | 86.95 ± 4.40 | 3/3 |
| 21 | $C_{24}{}^{13}C_{21}H_{94}O_4N^+$ | 733.7882 | 95.88 | 96.08 | 87.98 | 93.31 ± 4.62 | 3/3 |
| 22 | $C_{23}{}^{13}C_{22}H_{94}O_4N^+$ | 734.7915 | 100.00 | 96.85 | 90.32 | 95.72 ± 4.94 | 3/3 |
| 23 | $C_{22}{}^{13}C_{23}H_{94}O_4N^+$ | 735.7949 | 99.14 | 100.00 | 90.02 | 96.39 ± 5.53 | 3/3 |
| 24 | $C_{21}{}^{13}C_{24}H_{94}O_4N^+$ | 736.7983 | 92.45 | 93.20 | 83.41 | 89.68 ± 5.45 | 3/3 |
| 25 | $C_{20}{}^{13}C_{25}H_{94}O_4N^+$ | 737.8016 | 82.87 | 85.43 | 75.03 | 81.11 ± 5.42 | 3/3 |
| 26 | $C_{19}{}^{13}C_{26}H_{94}O_4N^+$ | 738.8050 | 69.01 | 63.87† | 64.57 | 65.82 ± 2.79† | 3/3 |
| 27 | $C_{18}{}^{13}C_{27}H_{94}O_4N^+$ | 739.8083 | 57.64 | 0.21 | 52.74 | 36.87 ± 31.84 | 3/3 |
| 28 | $C_{17}{}^{13}C_{28}H_{94}O_4N^+$ | 740.8117 | 45.19 | 0.38 | 41.62 | 29.06 ± 24.90 | 3/3 |
| 29 | $C_{16}{}^{13}C_{29}H_{94}O_4N^+$ | 741.8150 | 33.44 | 3.31 | 30.04 | 22.26 ± 16.50 | 3/3 |
| 30 | $C_{15}{}^{13}C_{30}H_{94}O_4N^+$ | 742.8184 | 23.49 | 25.45† | 21.35 | 23.43 ± 2.05† | 3/3 |
| 31 | $C_{14}{}^{13}C_{31}H_{94}O_4N^+$ | 743.8217 | 15.84 | 18.46† | 14.62 | 16.31 ± 1.97† | 3/3 |
| 32 | $C_{13}{}^{13}C_{32}H_{94}O_4N^+$ | 744.8251 | 8.92† | — | 7.92† | — | 2/3 |
| 33 | $C_{12}{}^{13}C_{33}H_{94}O_4N^+$ | 745.8284 | 5.68 | — | 5.03 | — | 2/3 |
| 34 | $C_{11}{}^{13}C_{34}H_{94}O_4N^+$ | 746.8318 | 3.09 | 0.73 | 2.71 | 2.18 ± 1.27 | 3/3 |
| 35 | $C_{10}{}^{13}C_{35}H_{94}O_4N^+$ | 747.8352 | 1.30 | 0.25 | 1.17 | 0.91 ± 0.57 | 3/3 |

| $^{13}C$ count | Candidate composition | Calculated *m/z* | L1 height (%) | L2 height (%) | L3 height (%) | Mean ± SD (%) | Reps found |
| --- | --- | --- | --- | --- | --- | --- | --- |
| 36 | $C_9{}^{13}C_{36}H_{94}O_4N^+$ | 748.8385 | — | — | 0.62$^†$ | — | 1/3 |
| 37 | $C_8{}^{13}C_{37}H_{94}O_4N^+$ | 749.8419 | 0.02 | 0.19$^†$ | 0.01 | 0.07 ± 0.10$^†$ | 3/3 |
| 38 | $C_7{}^{13}C_{38}H_{94}O_4N^+$ | 750.8452 | 0.04 | 0.37 | — | — | 2/3 |
| 40 | $C_5{}^{13}C_{40}H_{94}O_4N^+$ | 752.8519 | — | 0.50 | — | — | 1/3 |

†, 5 < |mass error| <10 mmu; unflagged matches, ≤5 mmu. A dagger on a mean denotes a flagged replicate. —, unavailable; mmu, $10^{-3}$ Da. L, labelled. Three independent cultures received $^{13}C$-pyruvate. Relative height (%) = 100 × selected intensity / maximum retained intensity per sample. Mean ± sample SD requires 3/3 matches. Screened M+0–M+45. Selection: strongest match within ≤5 mmu, otherwise minimum-error match at <10 mmu. Cell shading: relative height, 0–100% (white to grey-blue); mean ± SD cells are shaded by the mean.

**Supplementary Table S4 | Acetylated archaeol in unlabelled control cultures**

| Phase | Rep. | Ion composition | Calculated *m/z* | Observed *m/z* | Error (mmu) |
| --- | --- | --- | --- | --- | --- |
| Late exponential | C1 | $C_{45}H_{94}O_4N^+$ | 712.7177 | 712.7213 | +3.601 |
| Late exponential | C2 | $C_{45}H_{94}O_4N^+$ | 712.7177 | 712.7209 | +3.174 |
| Late exponential | C3 | $C_{45}H_{94}O_4N^+$ | 712.7177 | 712.7206 | +2.817 |
| Stationary | C1 | $C_{45}H_{94}O_4N^+$ | 712.7177 | 712.7210 | +3.224 |
| Stationary | C2 | $C_{45}H_{94}O_4N^+$ | 712.7177 | 712.7210 | +3.265 |
| Stationary | C3 | $C_{45}H_{94}O_4N^+$ | 712.7177 | 712.7211 | +3.380 |

†, 5 < |mass error| <10 mmu; unflagged matches, ≤5 mmu. mmu, $10^{-3}$ Da. C, control; C1–C3, three independent biological replicates. M+0 ammonium-adduct ions were selected by highest intensity within ≤5 mmu, otherwise minimum error at <10 mmu.

**Supplementary Table S5** | Candidate M+0 ions of long-chain fatty-acyl archaeols in pyruvate-grown cultures

| | | | **Labelled cultures** | | | **Unlabelled controls** | | |
| --- | --- | --- | --- | --- | --- | --- | --- | --- |
| **Lipid** | **Growth phase** | **Rep.** | **Observed *m/z*** | **Error (mmu)** | **RT (min)** | **Observed *m/z*** | **Error (mmu)** | **RT (min)** |
| FA(16:0)–AR | Late exponential | 1 | 908.9449 | +8.108$^†$ | 51.64 | 908.9407 | +3.836 | 51.62 |
| FA(16:0)–AR | Late exponential | 2 | 908.9424 | +5.606$^†$ | 51.67 | 908.9415 | +4.629 | 51.66 |
| FA(16:0)–AR | Late exponential | 3 | 908.9451 | +8.292$^†$ | 51.67 | 908.9415 | +4.690 | 51.67 |
| FA(16:0)–AR | Stationary | 1 | 908.9389 | +2.066 | 51.70 | 908.9413 | +4.507 | 51.65 |
| FA(16:0)–AR | Stationary | 2 | — | — | — | 908.9412 | +4.385 | 51.69 |
| FA(16:0)–AR | Stationary | 3 | 908.9454 | +8.597$^†$ | 51.65 | 908.9415 | +4.629 | 51.67 |
| FA(18:0)–AR | Late exponential | 1 | — | — | — | 936.9755 | +7.387$^†$ | 53.68 |
| FA(18:0)–AR | Late exponential | 2 | 936.9745 | +6.349$^†$ | 53.68$^‡$ | 936.9738 | +5.678$^†$ | 53.70 |
| FA(18:0)–AR | Late exponential | 3 | 936.9707 | +2.565 | 53.68$^‡$ | 936.9656 | -2.501 | 53.71 |
| FA(18:0)–AR | Stationary | 1 | — | — | — | 936.9768 | +8.669$^†$ | 53.74 |
| FA(18:0)–AR | Stationary | 2 | — | — | — | 936.9702 | +2.077 | 53.80 |
| FA(18:0)–AR | Stationary | 3 | 936.9767 | +8.608$^†$ | 53.71 | 936.9745 | +6.349$^†$ | 53.74 |

Cultures received either a 1:1 mixture of $^{13}C$-labelled and unlabelled pyruvate or unlabelled pyruvate alone. Numbers 1–3 denote independent biological replicates within each group. Calculated *m/z* for $[M + NH_4]^+$ (M+0): FA(16:0)–AR, $C_{59}H_{122}O_4N^+$, *m/z* 908.9368 and FA(18:0)–AR, $C_{61}H_{126}O_4N^+$, *m/z* 936.9681. Observed masses and retention times are from the apex scans of extracted ion traces (±10 mmu). Retention times were compared with unlabelled controls from the same LC–MS batch. †, absolute mass error >5 and <10 mmu. ‡, weak feature supported by two to five MS1 scans. Other reported features were supported by at least six MS1 scans. A dash denotes no group of matching scans. No matching ions were found in the run blank (extraction blank, solvent blank and medium blank) over the corresponding retention intervals. mmu, $10^{-3}$ Da.
